# When Molecular Handedness Rewrites Enzyme Selectivity

**DOI:** 10.64898/2026.12.17.774941

**Authors:** Chamika Ishani Goonetilleke, Shikha Shikha, Yugank Sandeep Shrivastava, Ethan Mates, Jagannath Mondal, Subhabrata Maiti, Ayusman Sen

**Author notes:** These authors contributed equally (Chamika Ishani Goonetilleke, Shikha Shikha, Yugank Sandeep Shrivastava).

## Abstract

Molecular chirality is fundamental to biological recognition, yet how chiral additives regulate enzyme activity remains poorly understood. Here, we describe a striking substrate-dependent reversal of inhibition of alkaline phosphatase (ALP) activity by added phenylalanine enantiomers. L-phenylalanine (L-Phe) strongly inhibits ALP-catalyzed phosphomonoester hydrolysis, whereas D-phenylalanine (D-Phe) becomes a substantially more potent inhibitor for phosphodiester substrates, exhibiting up to 50-fold stronger inhibition. This inversion extends to oligonucleotide substrates, where D-Phe preferentially suppresses cleavage of purine-rich sequences. Kinetic and thermodynamic analyses show that this stereochemical switch is not due to changes in overall enzyme-ligand affinity. Instead, molecular dynamics simulations reveal preferential stabilization of distinct substrate-derived catalytic intermediates by the two enantiomers. Our results establish that molecular handedness can be used to selectively redirect the activity of multifunctional enzymes across different reaction pathways.

## Introduction

Life’s homochirality: L-amino acids in proteins, D-sugars in carbohydrates and nucleotides, is a defining feature of biology, yet it is increasingly clear that D-amino acids are not passive stereochemical byproducts but active regulators of cellular function^1^. In bacteria, D-amino acids such as D-alanine and D-glutamate are key structural components of peptidoglycan, and D-amino acids in the cell wall contribute to resistance against proteases. In addition, released D-amino acids can regulate cell-wall architecture and biofilm development, and mixtures containing D-tyrosine, D-methionine, D-tryptophan, and D-leucine have been reported to inhibit or disperse biofilms in both medical and industrial contexts^1–5^. Recent work further highlights the biological significance of amino-acid chirality, showing that D-cysteine can impair tumor growth by inhibiting cysteine desulfurase NFS1, thereby linking an amino-acid enantiomer to selective modulation of enzyme activity^6^. In the nervous system, D-serine functions as a co-agonist at NMDA receptors, and D-aspartate can also activate NMDA receptor signaling^7,8^. Altered D-amino acid homeostasis and dysregulation of D-amino-acid oxidase (DAAO) have been linked to schizophrenia, motivating interest in DAAO as a therapeutic target^9–11^. In parallel, D-phenylalanine has been used as an enkephalinase inhibitor to potentiate endogenous opioid signaling and relieve chronic pain^12^.

Amino-acid-encoded biocatalytic self-assembly has been developed. Here handedness of different amino acids was used as chemical inputs to build and then break down temporary electronic wires that conduct electricity^13^. Additionally, recent research demonstrates how the left- or right-handed 3D configuration of molecules alone can completely control chemical reaction pathways and self-assembly without altering basic functional groups^14^.

Overall, understanding how differences in molecular handedness modulate enzyme activity therefore addresses a foundational question in chemical biology and has direct implications for rational stereoselective drug design, toxicity assessment, and biomaterials engineering. Enzymes typically exhibit strong enantioselectivity, giving rise to distinct kinetic parameters and regulatory behaviors for different substrate enantiomers^15,16^. Proteins, nucleic acids, and membranes rely on homochiral backbones to fold^17,18^, transmit signals, and recognize substrates, and chiral enzyme active sites often discriminate sharply between enantiomers, with distinct kinetic and regulatory consequences^19–21^. Additionally, substrate-selective small-molecule modulators have emerged as a distinct strategy for controlling enzyme activity, demonstrating that inhibitor efficacy can depend strongly on the identity of the substrate rather than solely on enzyme-inhibitor affinity^22^. While substrate-selective modulation establishes that enzyme inhibition can be governed by the substrate being processed, it remains unknown whether substrate-dependent catalytic states can rewrite the stereochemical preference of an inhibitor, causing opposite enantiomers to preferentially regulate distinct catalytic pathways. Furthermore, these insights are critical for advancing enzyme-based nanomotors, where principle of bioenergetics and chiral molecular fuel can be strategically deployed to dictate and guide their autonomous behavior^23–28^. Additionally, understanding these interactions is vital for deploying chiral fuels to regulate multi-enzyme reaction networks and power directional energy ratchets^29,30^.

Alkaline phosphatase (ALP) sits at an important link to these issues. This ubiquitous metalloenzyme participates in phosphate turnover at cell surfaces and in circulation, with roles in detoxifying endotoxin, modulating inflammation, and controlling mineralization in tissues such as bone and vasculature^31–34^. Dysregulated ALP activity has been linked to pathological calcification and neuronal damage, making ALP inhibition a promising strategy to modulate inflammatory signaling, neurodegeneration, and ectopic mineralization^31,32,34^. Classical ALP inhibitors include sulfonamides, purine derivatives (e.g., theophylline), and oxyanion mimics such as vanadate and molybdate, while among amino acids^32,35–37^, L-phenylalanine (L-Phe) is the best known inhibitor of intestinal ALP, characterized almost exclusively using simple phosphomonoester substrates. Notably, D-Phe shows minimal inhibition in this context, reinforcing the classical view that L-Phe is the “biologically relevant” enantiomer for ALP regulation^38–41^.

This work challenges this substrate-centric picture by showing that bovine intestinal ALP is highly competent in cleaving RNA and DNA-mimicking phosphodiester substrates such as 2-hydroxypropyl-4-nitrophenyl phosphate (HPNPP) and bis(4-nitrophenyl) phosphate (BPNPP), as well as fragmenting single-stranded oligonucleotides. These findings suggest that ALP can operate as a phosphodiesterase on nucleic acid-like substrates, opening a new dimension to its biological and pharmacological roles that goes beyond classical phosphomonoesterase activity. In this context, we show that D-Phe, traditionally regarded as less relevant for ALP regulation, exhibits 5-10-fold higher inhibitory potency than L-Phe toward phosphodiester hydrolysis, revealing a substrate-dependent reversal of enantiomer preference at a key enzyme governing extracellular phosphate chemistry. Molecular dynamics simulations of Ser111-bound catalytic intermediates indicate that L-Phe interacts more closely with the phosphomonoester-derived phosphoserine intermediate, whereas D-Phe engages the phosphodiester-derived Ser111-p-nitrophenyl phosphate intermediate more directly, providing a structural basis for this switch in stereochemical selectivity^42^.

Additionally, we find that D-Phe displays selectively higher inhibition of ALP-mediated cleavage of oligonucleotides bearing purine bases (adenine, guanine) than those containing predominantly pyrimidines (thymine, cytosine), suggesting that chiral effects at the active site couple to nucleobase identity and local microenvironment in ways that could be exploited for sequence-biased regulation of nucleic acid processing^41^. Thus, there is a strong, substrate-dependent chiral inversion in ALP inhibition where D-Phe becomes the more potent enantiomer for phosphodiester and oligonucleotide substrates. This work highlights how chiral amino acid additives can differentially tune enzyme activity across distinct reaction manifolds. These insights expand the conceptual framework for D-amino acid biology, and they have practical implications for the safe and effective use of D-Phe as an anti-inflammatory or neuromodulatory agent^43,44^, informing dose selection, off-target risk, and the design of next-generation stereochemically optimized ALP-targeted therapeutics.

## Results and Discussion

### Opposite stereochemical effects of phenylalanine enantiomers on ALP phosphomonoesterase activity

To determine whether amino acid chirality influences ALP inhibition, we first examined the effects of L- and D-phenylalanine (L-Phe and D-Phe) on the classical phosphomonoesterase activity of intestinal alkaline phosphatase (ALP). Previous studies have established L-Phe as an endogenous inhibitor of intestinal ALP, primarily through inhibition of phosphomonoester hydrolysis; however, whether this stereochemical preference arises from differential binding or catalytic regulation remains unclear.

Using bovine intestinal mucosa ALP (0.1 μM) in 100 mM HEPES buffer (pH 8.0), we quantified the hydrolysis of p-nitrophenyl phosphate (PNPP) in the presence of increasing concentrations of each enantiomer (**Fig. 1a**, **Table S1**). Consistent with previous reports, L-Phe strongly inhibited ALP-mediated PNPP hydrolysis, whereas D-Phe showed minimal inhibitory activity. At a fixed PNPP concentration of 0.25 mM, addition of 100 mM L-Phe reduced the initial reaction velocity (*V_i_*) by approximately 80%, while an equivalent concentration of D-Phe resulted in only ∼5% inhibition (**Fig. 1a**). Kinetic analysis using Lineweaver-Burk (LB) plots revealed that L-Phe inhibits PNPP hydrolysis through an uncompetitive mechanism, yielding an inhibitory constant (K*_iu_*) of 16 ± 2 mM. In contrast, D-Phe displayed substantially weaker inhibition, with a K*_iu_* value of 330 ± 30 mM, representing an approximately 20-fold decrease in inhibitory potency (**Table 1, Table S1**).

To determine whether this stereochemical preference extends beyond PNPP hydrolysis, we examined ALP-catalyzed hydrolysis of glucose-6-phosphate (G6P), another physiological phosphomonoester substrate. Similar to PNPP, L-Phe exhibited significantly stronger inhibition compared with D-Phe (**Fig. S1**), confirming that preferential inhibition by L-Phe is a general feature of ALP phosphomonoesterase activity. Furthermore, mixed-enantiomer (L-Phe + D-Phe) experiments revealed that increasing the fraction of L-Phe progressively enhanced ALP inhibition (**Fig. S1**), indicating that the inhibitory response is dominated by the stereochemical identity of the inhibitor rather than nonspecific amino acid effects.

Interestingly, despite their markedly different inhibitory efficiencies, L- and D-Phe exhibited comparable thermodynamic interactions with ALP. Isothermal titration calorimetry (ITC) measurements (**Fig. S2**) revealed nearly identical binding free energies (ΔG), enthalpic contributions (ΔH), and entropic components (ΔS) for both enantiomers, with dissociation constants (KD) in the range of 0.3-0.35 mM (**Table S2**, **Fig. S2**). These results indicate that the stereochemical preference observed during catalysis is not primarily determined by global binding affinity. Instead, the opposite inhibitory behavior likely originates from differences in how each enantiomer positions itself within the catalytic microenvironment and influences subsequent catalytic steps. These observations are consistent with previous studies demonstrating selective inhibition of ALP phosphomonoesterase activity by L-Phe^41,45^.

### Molecular chirality reverses ALP inhibition preference during phosphodiester hydrolysis

ALP is traditionally characterized as a phosphomonoesterase^46^; however, there is increasing evidence that this enzyme possesses substantial catalytic promiscuity, including phosphodiesterase activity toward synthetic organophosphate substrates and nucleic acid analogues^47,48^. This promiscuous activity is biologically and technologically relevant, contributing to phosphate scavenging, organophosphate degradation, and nucleic acid processing. Recent studies, including the present work, demonstrate that bovine intestinal alkaline phosphatase efficiently hydrolyzes DNA- and RNA-mimicking phosphodiester substrates, including bis(4-nitrophenyl) phosphate (BPNPP), 2-hydroxypropyl-4-nitrophenyl phosphate (HPNPP), and single-stranded oligonucleotides. However, whether molecular chirality regulates this alternative phosphodiesterase activity remains largely unexplored^49–51^.

We therefore investigated the effects of L- and D-Phe on ALP-mediated phosphodiester hydrolysis using BPNPP as a model substrate (**Fig. 1b, Fig. S3**). In the absence of Phe, BPNPP hydrolysis exhibited substantially different kinetic behavior compared with PNPP hydrolysis, with a V*_max_* of approximately 23 μM min^−1^ (1.5-times lower than PNPP) (**Table S1**) and a K*_M_* value of approximately 1710 μM (∼50 fold higher than PNPP) (**Table S1**). The ∼50-fold increase in K*_M_* and ∼75-fold reduction in catalytic efficiency (k*_cat_*/K*_M_*) (**Table S1**) relative to PNPP indicate weaker substrate recognition and reduced catalytic efficiency toward phosphodiester cleavage.

Unexpectedly, the stereochemical preference observed for phosphomonoester hydrolysis was completely reversed for phosphodiester substrates. Unlike the uncompetitive inhibition observed with PNPP, both L- and D-Phe displayed competitive inhibition toward BPNPP hydrolysis (**Table S1**), suggesting direct competition with substrate binding at the catalytic site. However, the magnitude of inhibition differed dramatically between enantiomers. The competitive inhibition constants (K*_ci_*) were approximately 7 mM for L-Phe and 350 mM for D-Phe, indicating that D-Phe acts as a ∼50-fold stronger inhibitor than L-Phe during phosphodiester hydrolysis (**Table 1**).

This substrate-dependent inversion in stereochemical preference reveals an unexpected regulatory role of amino acid chirality in enzyme catalysis. While L-Phe preferentially inhibits ALP activity toward phosphomonoester substrates, D-Phe becomes the dominant inhibitor when ALP processes phosphodiester substrates. Because phosphodiester substrates exhibit weaker intrinsic binding to the ALP active site, inhibitor positioning and stereochemical complementarity are likely to become more important determinants of catalytic regulation. Thus, we hypothesize that enhanced inhibitory activity of D-Phe may arise from a favorable stereochemical arrangement within the catalytic pocket that enables more effective disruption of phosphodiester substrate processing (see below for results from modeling).

**Figure 1.**
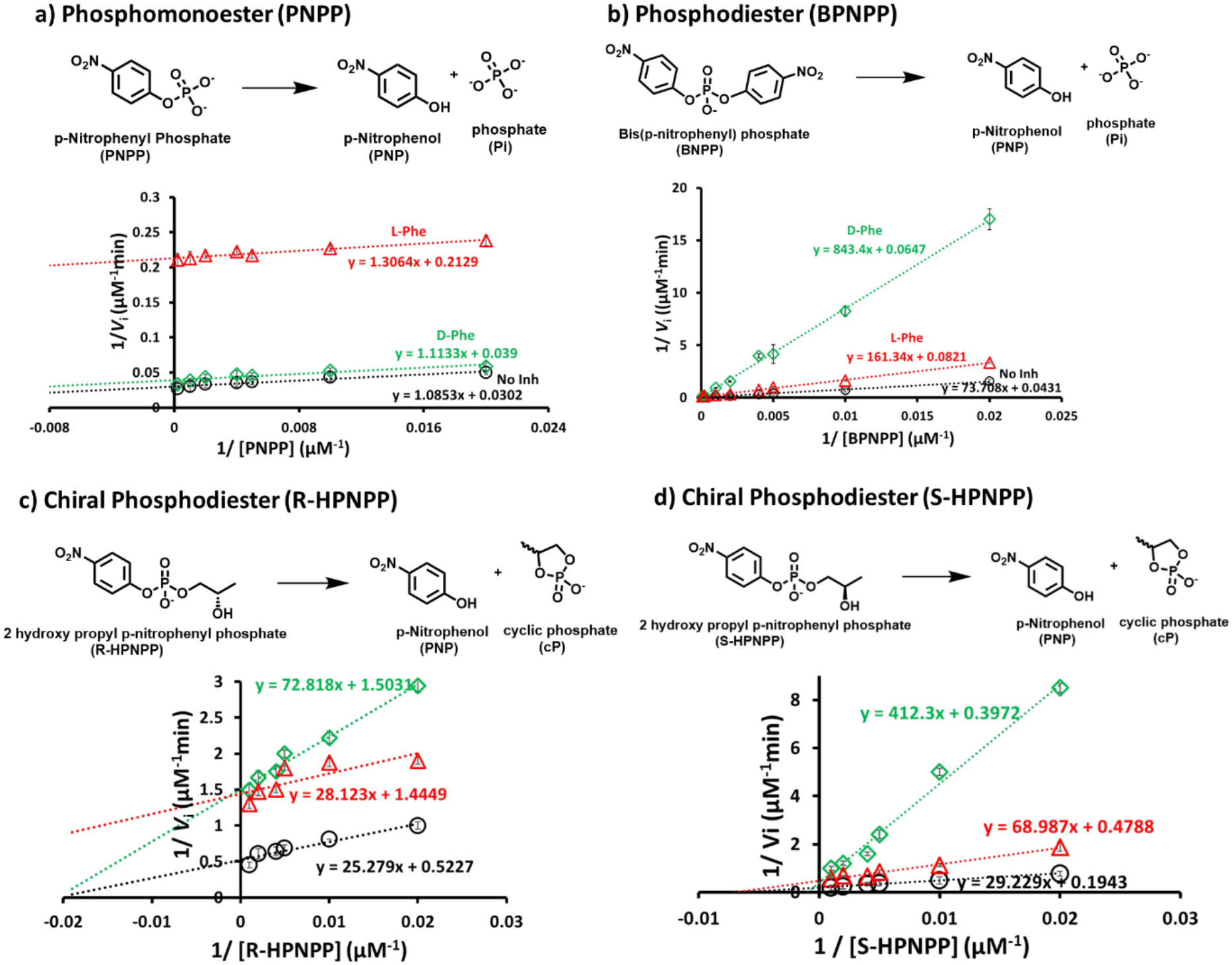
Reaction scheme and LB-plot of ALP-reactivity and L- and D-Phe induced inhibition of (a) phosphomonoester (PNPP), (b) phosphodiester (BPNPP), (c, d) chiral phosphodiester R- and S-HPNPP cleavage. Reaction condition: [ALP] = 0.1 mM, [L-Phe] = [D-Phe] = 100 mM (for a, c, d) and 50 mM (for b), [HEPES] = 100 mM, pH = 8, T = 25 °C. The reactions were followed by monitoring the amount of PNP formation at 400 nm (details in SI). The error bars are derived from 3 separate individual trials.

**Table 1:** *K*_I_ value and nature of inhibition of different substrates with L- and D-Phe inhibitors.

| **Substrate** | **Inhibitor** | ***K*<sub>I</sub> (mM)** | **Nature of Inhibition** |
|---|---|---|---|
| **PNPP** | **L-Phe** | **18 ± 2** | **Uncompetitive** |
|  | **D-Phe** | **360 ± 30** | **Uncompetitive** |
| **BPNPP** | **L-Phe** | **350 ± 35** | **Competitive** |
|  | **D-Phe** | **7.5 ± 1** | **Competitive** |
| **R-HPNPP** | **L-Phe** | **75 ± 15** | **Uncompetitive** |
|  | **D-Phe** | **50 ± 8** | **Non competitive** |
| **S-HPNPP** | **L-Phe** | **64 ± 10** | **Non competitive** |
|  | **D-Phe** | **17 ± 3 (competitive)<br>96 ± 12 (uncompetitive)** | **Mixed** |

The unexpected reversal in stereochemical preference observed for BPNPP hydrolysis prompted us to investigate whether this phenomenon extends to chiral phosphodiester substrates. We therefore examined ALP-catalyzed hydrolysis of the two enantiomeric forms of 2-hydroxypropyl-4-nitrophenyl phosphate (HPNPP) (**Fig. 1c, d**), an RNA-mimetic phosphodiester substrate synthesized following established procedures. Chiral phosphodiesters provide a unique opportunity to determine whether inhibitor selectivity arises from the substrate-dependent geometry of the catalytic intermediate rather than simply from differences in inhibitor binding.

In the absence of inhibitors, ALP displayed distinct catalytic responses toward the two HPNPP enantiomers (**Fig. 1c, d** and **Table S1**). Although the maximum reaction velocity (V*_max_*) for S-HPNPP hydrolysis was approximately 2.8-fold higher than that of R-HPNPP (**Table S1**), R-HPNPP exhibited a substantially lower K_M_ value (∼3.7-fold) (**Table S1**), indicating stronger substrate recognition. As a result, the catalytic efficiencies (k*_cat_* /K*_M_*) of the two enantiomers differed only modestly, with R-HPNPP exhibiting approximately 33% higher efficiency than S-HPNPP (**Table S1)**. Compared with the typical phosphomonoester substrate PNPP, ALP exhibited reduced catalytic efficiency toward both HPNPP enantiomers, consistent with the lower intrinsic reactivity of phosphodiester substrates (the ALP-efficiency for R-HPNPP and S-HPNPP were ∼22 and 30-fold lower than PNPP, respectively) (**Table S1**). Nevertheless, HPNPP hydrolysis remained more efficient than BPNPP cleavage (**Table S1**) (the ALP-efficiency for R-HPNPP and S-HPNPP were 3.5 and 2.5-fold higher than BPNPP, respectively), demonstrating that ALP can accommodate chemically diverse phosphodiester substrates.

We next investigated how substrate chirality influences inhibition by L- and D-Phe. Strikingly, D-Phe consistently exhibited stronger inhibition than L-Phe for both HPNPP enantiomers (**Table 1, Fig. S4)**, although the inhibitory mechanisms were strongly dependent on substrate stereochemistry. The mixed-enantiomer (L-Phe + D-Phe) experiments revealed that increasing the fraction of D-Phe progressively inhibited ALP (**Fig. S4)**. For R-HPNPP, L-Phe displayed predominantly uncompetitive inhibition with a K*_IU_* value of ∼75 mM, whereas D-Phe inhibited through a non-competitive mechanism with a K*_I_* value of ∼50 mM. Conversely, inhibition of S-HPNPP hydrolysis by L-Phe was non-competitive (K*_I_* = 64 mM), while D-Phe exhibited mixed inhibition with a dominant competitive component (K*_IC_* = 17 mM; K*_IU_* = 96 mM) (**Table 1**).

Together with the BPNPP results, these observations reveal a remarkable substrate-dependent inversion of stereochemical preference: L-Phe preferentially inhibits ALP phosphomonoesterase activity, whereas D-Phe becomes the more effective inhibitor of phosphodiesterase activity. Furthermore, the inhibitory potency toward HPNPP was lower than that observed for BPNPP (**Table 1**), suggesting that both the chemical nature and three-dimensional arrangement of the substrate influence how each Phe enantiomer interacts with the catalytic machinery.

The distinct inhibition mechanisms observed for different substrate-inhibitor combinations suggest that phenylalanine enantiomers do not simply compete for a single binding site. Instead, they appear to modulate ALP activity through stereochemically distinct interactions with the catalytic states generated during substrate turnover. This led us to investigate the molecular basis underlying this substrate-dependent stereochemical switch.

### Molecular basis of stereochemical inversion revealed by molecular dynamics simulations

To determine how amino acid chirality controls ALP inhibition at the molecular level, we modeled substrate-derived catalytic intermediates and evaluated the interactions of L- and D-Phe using molecular dynamics simulations. Because ALP catalysis proceeds through a covalent phosphoserine intermediate involving the catalytic residue Ser111, we focused on the structural differences between intermediates generated from phosphomonoester and phosphodiester substrates.

For PNPP hydrolysis, cleavage of the p-nitrophenol leaving group generates a phosphoserine intermediate at the active site (**Fig. 2a (i)**). L- and D-Phe were independently docked into this catalytic state, followed by 5 ns molecular dynamics simulations. Throughout the simulation trajectory, L-Phe maintained a closer and more persistent association with the phosphoserine intermediate compared with D-Phe (**Fig. 2b, c**). The average minimum distance between L-Phe and the intermediate was 0.265 nm, compared with 0.299 nm for D-Phe across the complete trajectory. This difference was maintained during the latter half of the simulation, where L-Phe remained closer (0.265 nm) than D-Phe (0.288 nm) (**Fig. S5**).

Consistent with these distance measurements, L-Phe exhibited substantially greater atomic contact with the phosphoserine intermediate across multiple interaction cutoffs. At a 0.35 nm cutoff, L-Phe formed an average of 5.7 contacts compared with 3.0 contacts for D-Phe, representing approximately a 2-fold increase. At the 0.60 nm cutoff, L-Phe maintained 67.1 contacts compared with 31.3 contacts for D-Phe during the latter half of the trajectory, also corresponding to a ∼2-fold increase in the mean number of atomic contacts (**Fig. 2f**; **Fig. S5**). These simulations provide a structural explanation for the experimentally observed preference of L-Phe toward ALP phosphomonoesterase inhibition: L-Phe preferentially stabilizes the catalytic intermediate formed during phosphomonoester hydrolysis.

We next examined the molecular origin of the opposite stereochemical preference observed for phosphodiester substrates. For BPNPP, ALP catalysis proceeds through a distinct intermediate in which Ser111 is covalently linked to a p-nitrophenyl phosphate species following departure of one p-nitrophenol leaving group (**Fig. 2a (ii)**). Initial docking studies using the intact BPNPP-Ser111 intermediate revealed that D-Phe preferentially occupied the catalytic pocket, whereas L-Phe adopted orientations distant from the active site (**Fig. S6**). To better represent the catalytically relevant state, we subsequently modeled the Ser111-p-nitrophenyl phosphate intermediate and performed molecular dynamics simulations for both enantiomers.

Unlike the phosphoserine intermediate generated from PNPP, the BPNPP-derived intermediate favored D-Phe interactions. Across the simulation trajectory, D-Phe maintained a slightly closer association with the catalytic intermediate compared with L-Phe, with average minimum distances of 0.262 nm and 0.267 nm, respectively (**Fig. 2d, e**). This preference became more pronounced during the latter half of the trajectory, where D-Phe remained at 0.256 nm compared with 0.266 nm for L-Phe.

Analysis of atomic contacts further supported preferential stabilization by D-Phe. At the 0.35 nm cutoff, D-Phe exhibited approximately 1.6-fold more contacts than L-Phe, while at the 0.60 nm cutoff D-Phe maintained ∼1.16-fold greater interaction frequency during the latter half of the simulation (**Fig. 2g**). Notably, Ser111 was present in the residue occupancy profile for D-Phe but absent for L-Phe at the 0.35 nm interaction cutoff (**Fig. S5**), indicating a more direct engagement of D-Phe with the catalytic center.

Together, these simulations establish a molecular basis for the substrate-dependent inversion of stereochemical preference. The phosphoserine intermediate generated from phosphomonoester hydrolysis creates a favorable environment for L-Phe recognition, whereas the phosphodiester-derived Ser111-p-nitrophenyl phosphate intermediate preferentially accommodates D-Phe. Therefore, the inhibitory effect of amino acid chirality emerges from stereochemical complementarity with specific catalytic states.

These findings reveal an unanticipated mechanism by which molecular handedness regulates enzyme function: the same enzyme can preferentially recognize opposite amino acid enantiomers depending on the chemical identity of the substrate being processed. This substrate-directed stereochemical regulation provides a new framework for understanding how chirality influences enzymatic pathways and offers opportunities for designing stereochemically selective enzyme modulators.

**Figure 2.**
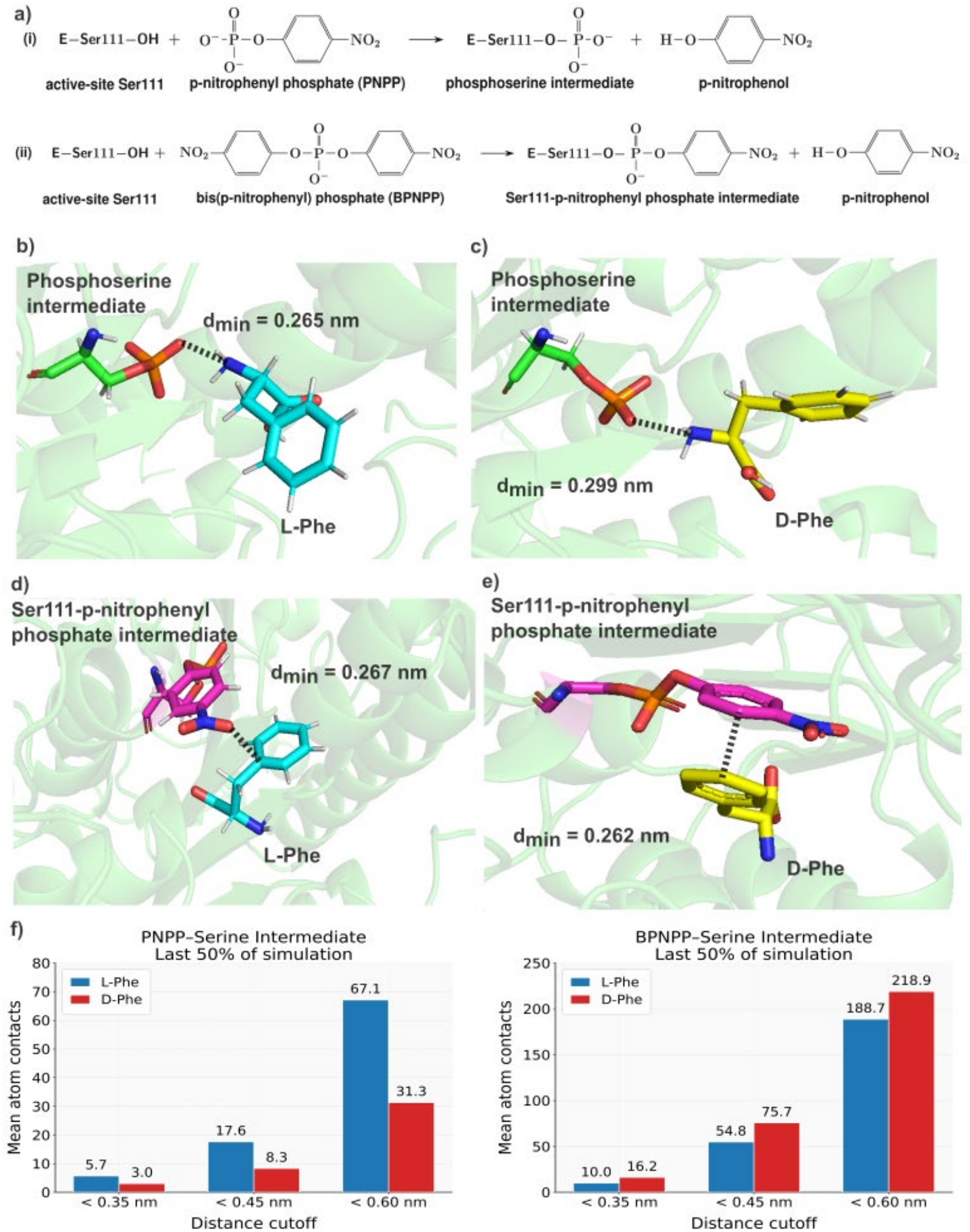
(a) The active-site reaction intermediate is unique for phosphomonoester (PNPP) and phosphodiester (BPNPP) substrates. (b, c) PNPP was modelled as a Ser111-phosphate (phosphoserine intermediate) for molecular dynamics simulations. The average minimum distance of the intermediate to the ligand (L-Phe and D-Phe) from the full simulation trajectory is denoted as denoted as d_min_. For the phosphoserine intermediate, L-Phe was found to have a lower average minimum distance to the intermediate than D-Phe. (d, e) BPNPP was modeled as Ser111-p-nitrophenyl phosphate intermediate. In this case, D-Phe was found to have a lower average minimum distance to the intermediate than L-Phe. (f, g) L-Phe and D-Phe mean atom contacts were plotted with the phosphoserine (SEP) and Ser111-p-nitrophenyl phosphate intermediates at three distance cutoffs: 0.35 nm, 0.45 nm, and 0.60 nm, where the 0.35 nm cutoff indicates the tightest direct contact. Overall, L-Phe has higher contacts with SEP compared to D-Phe. However, the trend is reversed for the Ser111-p-nitrophenyl phosphate intermediate, where D-Phe has higher contacts at all cutoffs than L-Phe.

### D-Phenylalanine selectively regulates ALP-mediated oligonucleotide cleavage through nucleobase-dependent interactions

The substrate-dependent reversal in ALP inhibition observed with synthetic phosphodiesters prompted us to investigate whether amino acid chirality could similarly regulate the processing of biologically relevant phosphodiester polymers. Unlike small-molecule substrates, oligonucleotides present additional levels of structural complexity, including sequence-dependent base interactions, conformational flexibility, and secondary structure formation. Mammalian alkaline phosphatases exhibit broad phosphate-substrate specificity, catalyzing the dephosphorylation of nucleotides and terminal phosphate groups on DNA, RNA, and synthetic oligonucleotides^20,49–53^. In the present study, bovine intestinal ALP also cleaved short single-stranded oligonucleotides to yield nucleosides and inorganic phosphate, indicating previously underappreciated phosphodiesterase- or nuclease-like promiscuity. Whether this alternative catalytic activity is regulated by stereochemical interactions with amino acid enantiomers, however, remains unknown.

To investigate this possibility, we examined ALP-mediated hydrolysis of defined 9-mer deoxyribonucleotide substrates composed exclusively of adenine (A_9_), thymine (T_9_), guanine (G_9_), or cytosine (C_9_) residues. Prior to studying oligonucleotide cleavage, we first evaluated ALP activity toward the corresponding nucleotide monophosphates (dAMP, dTMP, dGMP, and dCMP), which represent phosphomonoester substrates and provide a direct comparison with the established L-Phe preference observed for PNPP and G6P hydrolysis (**Fig. 3, Fig. S8**). Reactions were performed using 0.1 μM ALP, 90 μM nucleotide monophosphate or 10 μM oligonucleotide substrates while maintaining comparable phosphate concentrations.

**Figure 3.**
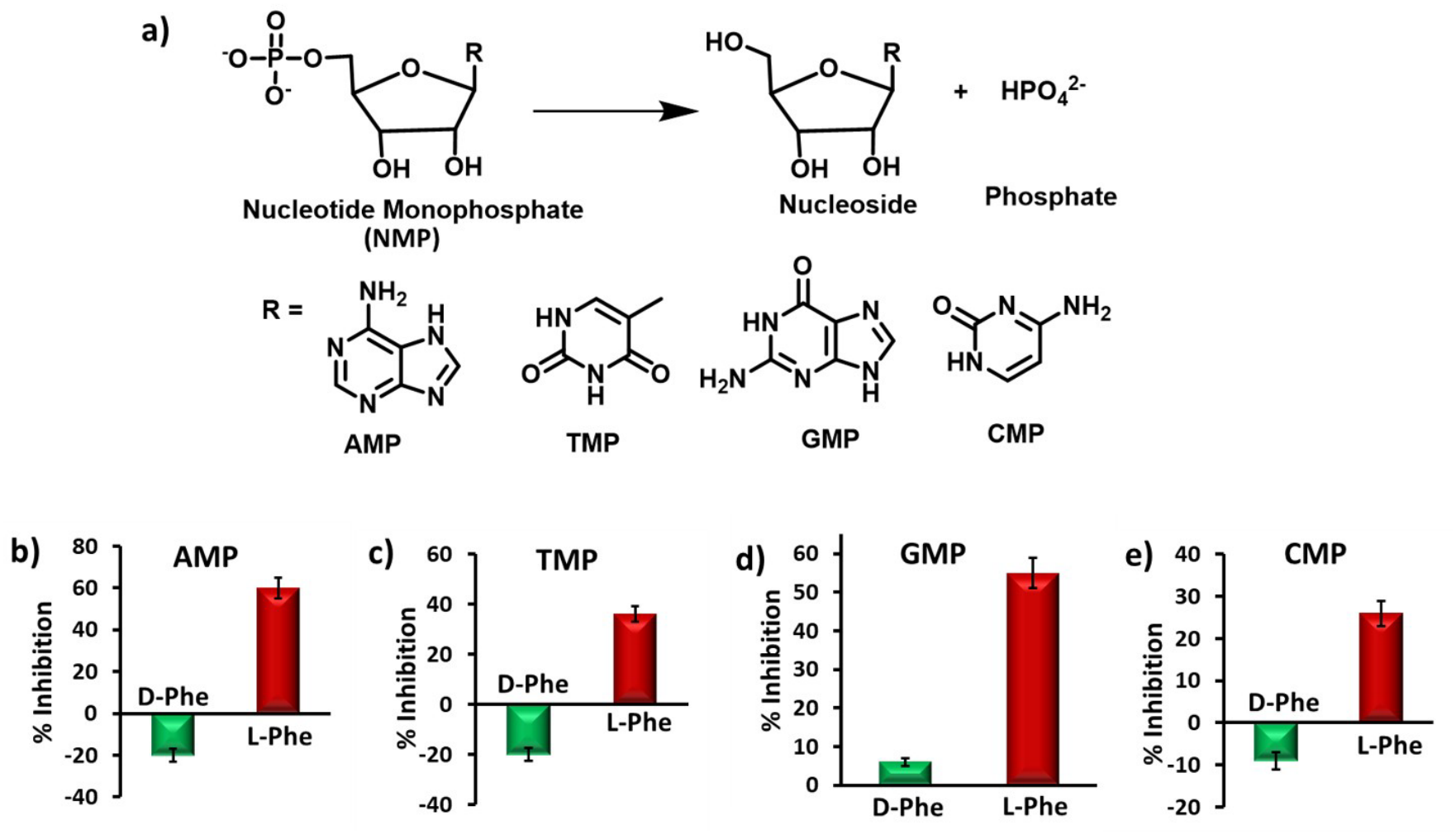
(a) Schematic of the reactions for nucleotide cleavage by ALP. Inhibitory efficiency of L- and D-Phe for (b) AMP (c) TMP (d) GMP (e) CMP nucleotide monophosphate hydrolysis. Experimental conditions: [ALP] = 10 nM, [NMP] = 90 µM, [D-Phe] = 25 mM, [L-Phe] = 25 mM in 100 mM HEPES Buffer, pH = 8 at 25 ֯c. The reaction was followed by HPLC analysis. The error bars are derived from 3 separate individual trials.

Consistent with previous observations for phosphomonoester substrates, ALP-mediated hydrolysis of nucleotide monophosphates exhibited a stronger L-Phe inhibition. Among the tested substrates, dAMP hydrolysis showed the highest catalytic efficiency, approximately 2–3-fold greater than dTMP, dGMP, and dCMP (**Fig. S8**). Addition of 100 mM L-Phe resulted in substantial inhibition of dAMP and dGMP hydrolysis (∼60%), whereas inhibition was weaker for dTMP (∼40%) and dCMP (∼25%) (**Fig. 3, Fig. S8**). In contrast, D-Phe showed negligible inhibitory activity toward all nucleotide monophosphate substrates (**Fig. 3, Fig. S8**). These results further confirm that for phosphomonoester cleavage, L-Phe is a stronger inhibitor for ALP, independent of the specific nucleobase identity.

We next examined whether this stereochemical preference was preserved when ALP processed phosphodiester-linked oligonucleotide substrates. ALP exhibited the highest activity toward A_9_, followed by T_9_, C_9_, and G_9_ (**Fig. 4**). The reduced activity toward G_9_ and C_9_ likely originates from their increased structural stability, as guanine- and cytosine-rich sequences possess stronger hydrogen-bonding interactions and greater propensity for secondary structure formation, which can limit accessibility of phosphodiester bonds to the catalytic site.

Remarkably, D-Phe emerged as the more effective inhibitor for purine-rich oligonucleotide substrates. For A_9_ cleavage, D-Phe exhibited approximately sixfold stronger inhibition compared with L-Phe, despite showing negligible activity against AMP hydrolysis (**Fig. 4**). Similarly, although G_9_ was hydrolyzed relatively slowly, D-Phe still demonstrated approximately twofold higher inhibitory efficiency than L-Phe (**Fig. 4**). This inversion mirrors the stereochemical preference observed for synthetic phosphodiester substrates such as BPNPP and HPNPP, suggesting that D-Phe preferentially interacts with catalytic states associated with phosphodiester bond cleavage. Interestingly, this stereochemical preference was dependent on nucleobase identity. For T_9_, a pyrimidine-rich substrate, L-Phe remained slightly more effective than D-Phe, whereas no significant inhibition by either enantiomer was observed for C_9_.

**Figure 4.**
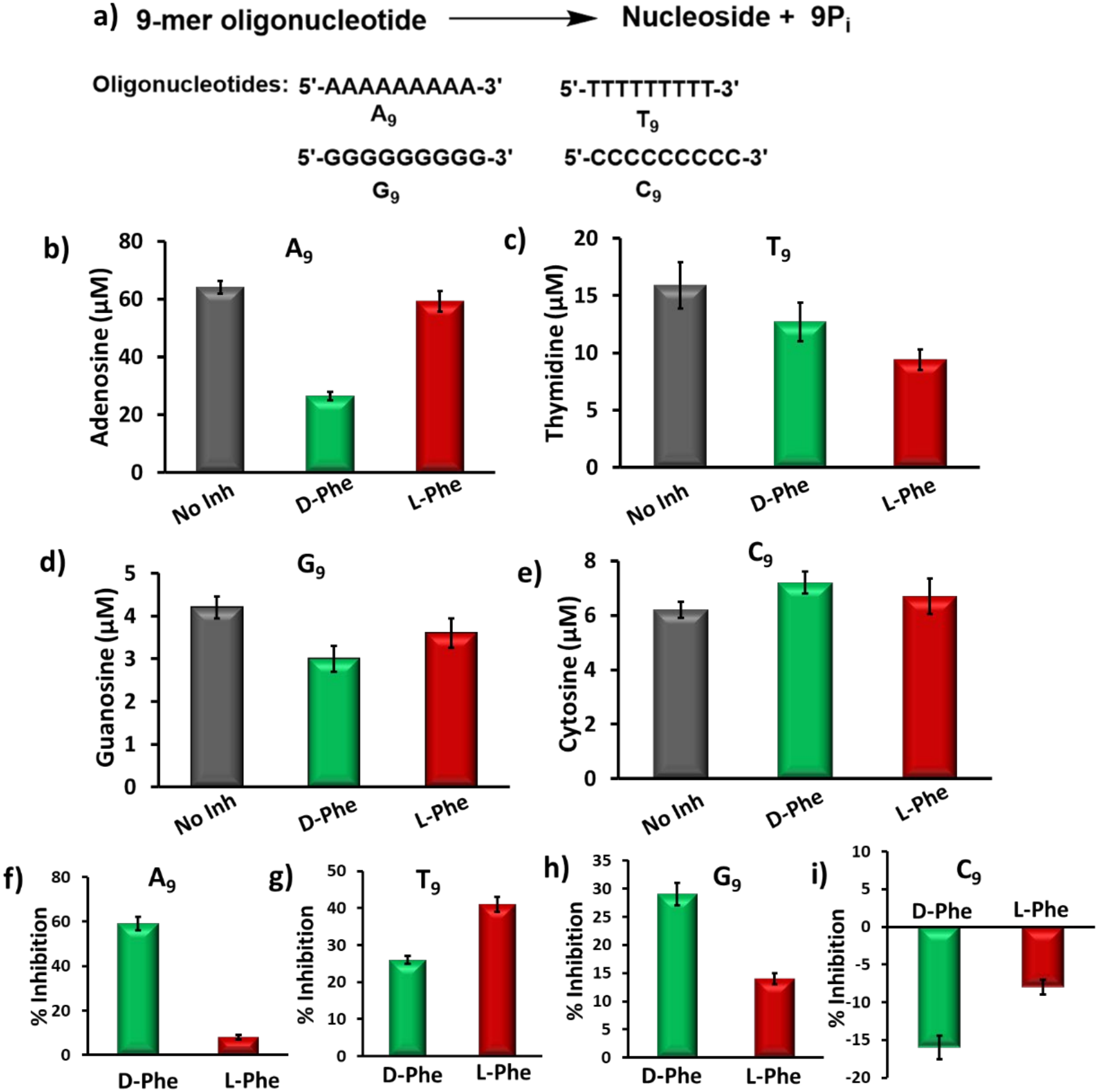
(a) Schematic of the reaction for 9-mer oligonucleotide cleavage by ALP. The plots represent the concentration of mononucleoside formation upon hydrolysis of 9-mer oligonucleotides in the presence of inhibitors: (b) A_9_, (c) T_9_, (d) G_9_, (e) C_9_. Plots (f), (g), (h), and (i) represent the Inhibitory efficiency of L- and D-Phe for 9-mer oligonucleotide hydrolysis. Experimental conditions: [ALP] = 10 nM, [9-mer oligonucleotides] = 10 µM, [D-Phe] = 25 mM, [L-Phe] = 25 mM in 100 mM HEPES Buffer, pH = 8 at 25°C. The reaction was followed by HPLC analysis. The error bars are derived from 3 separate individual trials.

Together, these findings demonstrate that amino acid chirality can regulate enzymatic processing of nucleic acid substrates in a sequence-dependent manner. While L-Phe preferentially inhibits ALP-mediated cleavage of simple phosphomonoesters and nucleotide monophosphates, D-Phe selectively suppresses cleavage of purine-rich phosphodiester-linked oligonucleotides. This substrate-class-dependent inversion highlights an unexpected layer of stereochemical regulation in enzyme catalysis, where the efficacy of inhibitor chirality is dictated not only by the enzyme active site but also by the chemical and structural characteristics of the substrate being processed.

Beyond providing mechanistic insight into ALP regulation, these findings suggest that D-amino acids may serve as tunable modulators of nucleic acid-processing enzymes. Given the increasing interest in D-amino acids as bioactive molecules in antimicrobial, neurological, and therapeutic applications, understanding their stereoselective interactions with multifunctional enzymes may provide new strategies for designing selective enzyme regulators.

## Conclusions

In summary, we uncovered an unexpected principle of stereochemical regulation in enzyme catalysis in which the inhibitory preference of an added amino-acid enantiomer is dictated by the chemical identity of the substrate being processed. Using intestinal alkaline phosphatase (ALP) as a model system, we show that L-phenylalanine (L-Phe) preferentially inhibits phosphomonoester hydrolysis. However, D-phenylalanine (D-Phe) becomes substantially more potent toward phosphodiester substrates, with inhibition enhanced by up to 50-fold. This stereochemical inversion further extends to oligonucleotide substrates. We find D-Phe preferentially suppresses cleavage of purine-rich sequences, demonstrating that substrate architecture can introduce an additional level of stereochemical control.

Kinetic and thermodynamic measurements indicate that this reversal cannot be explained simply by differences in overall enzyme-ligand affinity. Molecular dynamics simulations instead reveal that the two enantiomers preferentially engage distinct substrate-derived catalytic intermediates, providing a molecular basis for the observed switch in inhibitory preference. These results establish that stereoselectivity in enzyme regulation can emerge dynamically from the interplay among enzyme, substrate, and catalytic intermediate rather than being an intrinsic property of the enzyme–ligand pair alone.

More broadly, our results establish a chemical principle by which molecular handedness can be used to selectively redirect the activity of multifunctional enzymes across different reaction pathways. Such substrate-dependent chiral regulation could provide a means of programming enzyme networks in which the same enzyme responds differently to distinct chemical inputs. This concept may be particularly relevant to emerging nonequilibrium chemical systems, where chiral molecules and fuels are used to control enzyme-powered directional energy transduction, and dynamic supramolecular assembly. In such systems, the ability of a single chiral input to selectively regulate one catalytic pathway while leaving another comparatively unaffected could provide a molecular mechanism for encoding directionality, switching, or pathway selection. The present findings therefore suggest that systematic exploration of D-/L-amino-acid pairs across promiscuous enzymes and chemically diverse substrates may uncover broader classes of substrate-directed stereochemical regulation. Rather than treating chirality solely as a determinant of molecular recognition, it can be viewed as a tunable chemical input for controlling catalytic states, reaction pathways, and emergent behavior in biological and synthetic systems.

## Resource availability

### Lead contact

Requests for further information and resources should be directed to the lead contact, Ayusman Sen.

### Materials availability

This study did not generate new materials.

### Data and code availability

The data that support the findings of this study are presented in Supporting Information, which contains details of Materials and Methods, Molecular Modelling and Simulation, Supplementary Figures, Supplementary Tables, and Supplementary References. Additional information can be obtained from A.S. upon reasonable request.

## Acknowledgments

We gratefully acknowledge funding of the research by the Sloan Foundation (Grant No. G-2023-19642). S.M. acknowledges financial support from the Department of Biotechnology, Government of India (Project No. BT/PR55084/BSA/33/296/2024). We gratefully acknowledge the Biomolecular Interaction Facility and the X-Ray Crystallography and Scattering Core Facility at Penn State’s Huck Institutes of the Life Sciences, as well as Dr. Neela Yennawar and Julia Fecko, for their support and assistance.

## Author contributions

S.M. and A.S. conceived the research and S.M., A.S., and C.I.G. developed experiments. J.M. planned the modelling. C.I.G., S.S., E.M. conducted all the experiments. Y.S.S. performed the modelling. All authors contributed to the writing of the manuscript.

