## Supplemental Information for "When Molecular Handedness Rewrites Enzyme Selectivity"

Email: jmondal@tifrh.res.in, smaiti@iisermohali.ac.in, asen@psu.edu


#### Table of contents


**A. Materials and Methods ..........**

**B. Kinetics Study of ALP with phosphomonoesters as the substrate ..........**

**C. Isothermal Titration Calorimetry ..........**

**D. Kinetics Study of ALP with phosphodiesters as the substrates ………………………….**

**E. Molecular Modelling and Simulation …………………………………………………….**

**F. HPLC Analysis…………………………………………...………………………………….**

**G. References ……………………………………………………………………………….....**


#### A. Materials and Methods

All commercially available reagents were utilized without any additional purification. All oligonucleotide sequences, adenosine 5′ monophosphate disodium salt (AMP), p-nitrophenyl phosphate (PNPP), bis(4-nitrophenyl) phosphate (BPNPP), and alkaline phosphatase (ALP) from bovine were purchased from Sigma-Aldrich. Guanosine 5′ monophosphate disodium salt (GMP), thymidine 5’ monophosphate disodium salt (TMP), adenosine, guanosine, cytidine, thymidine, dipotassium phosphate ($K_2HPO_4$), potassium dihydrogen phosphate ($KH_2PO_4$), HEPES (4-(2- hydroxyethyl)-1-piperazineethanesulfonic acid), were purchased from Sisco Research Laboratory (SRL), India. Cytidine 5′ monophosphate disodium salt (CMP) was purchased from TCI Chemicals India. Formic acid (HCOOH) and p-nitrophenol (PNP) were also purchased from SRL India. HPLC-grade methanol and acetonitrile from Sigma-Aldrich were used for both HPLC studies and synthesis.

#### UV-Visible Spectroscopy

UV-visible spectroscopy was used to determine the stock solution concentrations based on their molar extinction coefficients. By precisely weighing the material and examining its UV spectra, all of the molar extinction coefficient values were calculated. Stock solutions of alkaline phosphatase (ALP) and other samples were prepared using these molar extinction coefficients $\varepsilon_{280}$ (alkaline phosphatase from calf intestine) = 106 400 $M^{-1}$ $cm^{-1}$ , $\varepsilon_{310}$ (PNPP) = 9800 $M^{-1}$ $cm^{-1}$ , $\varepsilon_{290}$ (BPNPP) = 18000 $M^{-1}$ $cm^{-1}$ , $\varepsilon_{290}$ (R /S- HPNPP) = 8700 $M^{-1}$ $cm^{-1}$, $\varepsilon_{259}$

(AM/D/TP) = 15400 $M^{-1}$ $cm^{-1}$ , $\varepsilon_{253}$(GMP) = 13700 $M^{-1}$ $cm^{-1}$ ,$\varepsilon_{267}$(TMP) = 10200 $M^{-1}$ $cm^{-1}$ , $\varepsilon_{272}$(CMP) = 9100 $M^{-1}$ $cm^{-1}$, UV-vis studies were performed using a Varian Cary 60 (Agilent Technologies) spectrophotometer. Using $\varepsilon_{400}$(PNP) = 11000 $M^{-1}$ $cm^{-1}$, product formation (PNP) was calculated. For the entire kinetics study, a cuvette with a path length of 1 cm was used, and the total reaction volume in the cuvette was fixed at 1 ml. All measurements were performed at 25 °C.

#### HPLC analysis

An Agilent 1260 Infinity II instrument was used for HPLC analysis, and a $C_{18}$ 4 μm, 150 × 4.6 mm column was used for chromatographic separations at 25 °C. The mobile phase consists of A: 150 mM potassium phosphate buffer, pH 7, with 0.1% HCOOH, and B: methanol (MeOH) with 0.1% HCOOH. The system was operated isocratically (80: 20; buffer: MeOH) with a flow rate of 0.6 mL $min^{-1}$, the injection volume was 20 μL, and the column temperature was maintained at 25 °C. The wavelengths used for detection were 259, 253, 272, and 267 nm. HPLC retention times are shown in Figures **S7, S9,** and **S10**.

#### ITC (isothermal titration calorimetry)

ITC experiments were conducted using Affinity ITC with an autosampler from TA Instruments. 1 mM ALP and 10 mM D- and L-phenylalanine solutions were prepared in DI water. In each titration, 2 µl of amino acid solution was injected into a cell containing 500 µl of ALP solution using a syringe. The titration was conducted every 3 minutes for 25 cycles at 25°C. We used the same volume of the corresponding buffer solutions in the cell as control groups.

For data analysis, the average of the last five titration points in the ALP group was subtracted from the titration results, and independent fitting was applied to determine the dissociation constant ($K_d$), stoichiometry (n), enthalpy ($\Delta H$), and entropy ($\Delta S$) of the binding between ALP and D/L-phenylalanine (**Table S2, Fig. S2**).

#### Synthesis of the Substrate R-(+)/S-(−)-hydroxypropyl p-nitrophenyl phosphate (HPNPP)

According to the literature, R-(+)/S-(−)-Hydroxypropyl p-nitrophenyl phosphate (R-HPNPP) was synthesized[1]. An ion exchange column (IR-120 $H^+$) was used to process a solution of disodium p-nitrophenyl phosphate (300 mg, 0.808 mmol) in 2 mL of water. A UV laser was used to confirm the presence of p-nitrophenyl phosphate (PNPP) in portions of the eluent that were collected and spotted on silica TLC plates. After being moved to a round-bottom flask, the PNPP-containing eluents were basified to pH 8 using an aqueous ammonia solution.

After adding R-(+)/S-(−)-propylene oxide (8.3 g, 10 mL, 0.14 mol) dropwise to the flask's solution, the mixture was agitated for 48 hours at 30 °C. The aqueous solution was concentrated to about 4-5 mL at room temperature after the surplus epoxide was eliminated using a rotary evaporator. Eluent fractions were collected in test tubes and examined under UV light on silica plates after this concentrated solution was run through an IR-120 $H^+$ ion exchange column. A saturated barium hydroxide solution (filtered before use) was added dropwise to the fractions containing the chemical in a flask until the pH reached 6.9. A rotary evaporator operating under vacuum at room temperature was then used to thicken the mixture to 2-3 mL. Dropwise additions of ethanol (2-3 mL) to the concentrated solution produced a white precipitate that was filtered off. After the filtrate was allowed to dry at room temperature, 2-3 mL of acetone was gradually added while continuously stirring, causing an off-white precipitate to develop. The barium salt of R-(+)/S-(−)-HPNPP was obtained as an off-white solid after this precipitate was filtered and dried. The final product characterization was done using NMR and a polarimeter.

#### Molecular modelling and simulation

Molecular models were constructed to examine the inhibition differences of L-Phe and D-Phe with the substrate intermediate of bovine alkaline phosphatase. The amino-acid sequence of the enzyme was obtained from UniProt (accession number P19111). AlphaFold3[2] was used for structural prediction, with two $Zn^{2+}$ ions, one $Mg^{2+}$ ion specified at the catalytic site, and one structural $Ca^{2+}$ ion included in the structure. The SMILES strings of L-Phe (PubChem CID: 6140) and D-Phe (PubChem CID: 71567) were obtained from PubChem. For the p-nitrophenyl phosphate substrate (PNPP) system, the phosphoserine intermediate was modelled at the Ser111 residue using CHARMM-GUI[4]. Ser111 was phosphorylated using the SP2 patch, representing the Ser111-phosphate intermediate formed after departure of the p-nitrophenol leaving group, as shown in Figure 2a(i). L-Phe and D-Phe were docked using Protenix[3], and the best-ranked docking poses were used as the starting structures for molecular-dynamics simulations.

For the BPNPP substrate, two intermediate covalent models were generated. In the first model, a full substrate model was generated in Protenix in which BPNPP was covalently linked through its central phosphorus atom to the side-chain oxygen atom of the active-site Ser111 residue, with both p-nitrophenyl groups retained. This structure before the leaving group departure is shown in **Fig. S6 a, c**. In this case, L-Phe docked away from the active site, whereas D-Phe was docked into the active site by Protenix. In the second model, one p-nitrophenyl group was removed to represent departure of the first leaving group, while the second p-nitrophenyl group remained attached to Ser111. This structure therefore represents the BPNPP-enzyme intermediate formed by cleavage of one P–O bond, and is shown in **Fig. S6b, d**. This model was used as the starting structure for direct molecular-dynamics comparisons of L-Phe and D-Phe binding within the active site. The stereochemistry of L-Phe and D-Phe and the connectivity of the ligand and modified residue were inspected manually in the generated structures before simulation.

The molecular-dynamics systems were prepared using CHARMM-GUI[4]. Parameters for the non-standard ligand–substrate intermediate molecules were assigned through the CHARMM General Force Field (CGenFF)[5]. The stereochemistry of L-Phe and D-Phe was represented using dash-wedge where the chirality of L-Phe and D-Phe was preserved. The protein-ligand complex was placed in a rectangular water box with a minimum distance of 1.0 nm between the solute and the box boundary and was solvated using the TIP3P water model. Potassium and chloride ions were added to a concentration of 0.15 M KCl.

The systems were first subjected to energy minimization using the steepest-descent algorithm for a maximum of 5000 steps, with an energy-minimization tolerance of 1000 kJ $mol^{-1}$ $nm^{-1}$. Position restraints were applied during minimization and equilibration. Energy minimization was followed by a 125 ps position-restrained equilibration in the canonical NVT ensemble using a timestep of 1 fs. The temperature was maintained at 303.15 K using the stochastic velocity-rescaling thermostat with a coupling constant of 1.0 ps. Production molecular-dynamics simulations were performed for 5 ns in the NPT ensemble using GROMACS version 2024.5[6] and the CHARMM36 force field[7]. A timestep of 2 fs was used. The temperature was maintained at 303.15 K using the velocity-rescaling thermostat with a coupling constant of 1.0 ps. Pressure was maintained isotropically at 1 bar using the C-rescale barostat, with a coupling constant of 5.0 ps and a compressibility of $4.5 \times 10^{-5}$ $bar^{-1}$. Periodic boundary conditions were applied in all three spatial dimensions. Long-range electrostatic interactions were calculated using the Particle-mesh Ewald method, with a real-space electrostatic cutoff of 1.2 nm, fourth-order interpolation, and a Fourier-grid spacing of 0.12 nm. Lennard-Jones interactions were treated using the Verlet cutoff scheme and a force-switching function between 1.0 and 1.2 nm. Bonds involving hydrogen atoms were constrained using the LINCS algorithm. Production simulations were performed without positional restraints.

Before analysis, trajectories were corrected for periodic boundary conditions. The interaction of L-Phe or D-Phe with the substrate-derived catalytic intermediate was quantified using minimum-distance, atom-contact, and residue-contact-occupancy analyses. For each trajectory frame, the minimum distance was defined as the shortest distance between any atom of the phenylalanine inhibitor and any atom of the complete Ser111-linked intermediate. For the PNPP system, the intermediate comprised phosphoserine at Ser111, whereas for the BPNPP system it comprised Ser111 together with the covalently attached one-pNP phosphate group. The reported average minimum distance was calculated by averaging the per-frame minimum distances.

Atom contacts were defined as ligand-substrate-intermediate atom pairs separated by less than 0.35, 0.45, or 0.60 nm. The number of atom pairs satisfying each cutoff was calculated for every frame and averaged over the trajectory to obtain the mean number of atom contacts. The 0.35 nm cutoff was used to represent the closest direct contacts, and the 0.45 and 0.60 nm cutoffs were used to indicate the binding site.

Protein-residue contact occupancy was calculated independently for each protein residue. A residue was considered to contact the inhibitor ligand (L-Phe/D-Phe) in a given frame when at least one of its atoms was within 0.35 nm of any inhibitor atom. Occupancy was expressed as the fraction of analysed trajectory frames satisfying this condition. For this residue-level analysis, only the atoms belonging to the protein residue were considered; the phosphate or p-nitrophenyl phosphate group covalently attached to Ser111 was not included as part of the residue selection. Molecular structures and final trajectory snapshots were visualized using PyMOL[8] and VMD[9]. Numerical processing and plotting were performed using Python with NumPy, Matplotlib, and GROMACS analysis tools.

#### B. Kinetics Study of ALP with phosphomonoesters as the substrate.

**Table S1:** Inhibition mechanism for D-Phe and L-Phe

| SUBSTRATE | INHIBITOR | $V_{MAX}$ | $K_M$ | $k_{CAT}/K_M$ | $K_I$ (mM) | INHIBITION NATURE |
|---|---|---|---|---|---|---|
| PNPP | No Inh | 33 | 35 | 10 | | |
| | L Phe | 25 | 28 | 11 | 18 ± 2 | Uncompetitive-type |
| | D Phe | 4.7 | 6.1 | 15 | 360 ± 30 | Uncompetitive-type |
| **BPNPP** | No Inh | 23 | 1710 | 0.13 | | |
| | L Phe | 12 | 1965 | 0.06 | 350 ± 35 | competitive |
| | D Phe | 15 | 13035 | 0.01 | 7.5 ± 1 | competitive |
| **R-HPNPP** | No Inh | 1.8 | 40 | 0.45 | | |
| | L Phe | 0.69 | 19 | 0.36 | 75 ± 15 | Uncompetitive-type |
| | D Phe | 0.6 | 48 | 0.13 | 50 ± 8 | Non competitive |
| **S-HPNPP** | No Inh | 5.1 | 150 | 0.34 | | |
| | L Phe | 2 | 144 | 0.14 | 64 ± 10 | Non competitive |
| | D Phe | 2.5 | 1038 | 0.02 | 96 ± 12*<br>17 ± 3** | mixed |

Units for $V_{max}$, $K_M$, $K_{CAT,}$ and $K_I$ are $mMs^{-1}$, mM, $M^{-1}s^{-1}$, and mM.

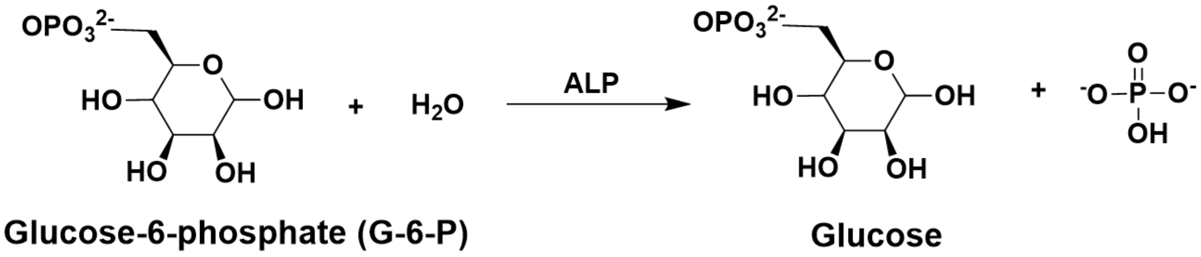


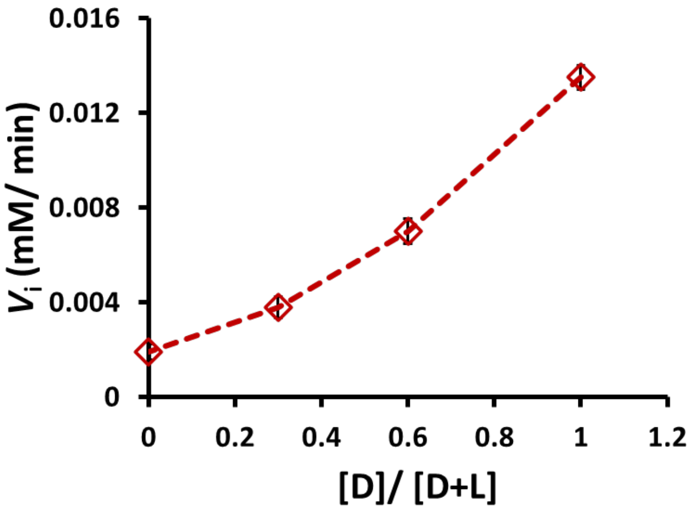


**Figure S1:** Plot representing the rate of glucose formation with increasing added D-Phe concentration with respect to the total inhibitor (D,L-Phe) concentration in the reaction mixture. [ALP] = 100 nM, [D-Phe] = 0, 25, 50, 100 mM, [L-Phe] = 100, 50, 25, 0 mM in 100 mM HEPES Buffer, pH = 8 at 25 °C. The error bars are derived from 3 separate individual trials.

#### C. Isothermal Titration Calorimetry

**Table S2.** Thermodynamics aspects of ALP binding with D-Phe and L-Phe.

| Inhibitor | Dissociation Constant/ $K_d$ (M) | Stoichiometric Ratio/ N | Enthalpy/ ΔH (Kcal/mol) | Entropy/ ΔS (cal/ molK) | Gibbs Free Energy/ ΔG (Kcal/mol) |
| --- | --- | --- | --- | --- | --- |
| **L-Phe** | $3.149 \times 10^{-4} \pm 9.271 \times 10^{-5}$ | 1.001 ± 0.098 | -0.969 ± 0.138 | 12.77 | -4.774 |
| **D-Phe** | $3.621 \times 10^{-4} \pm 7.180 \times 10^{-5}$ | 1.026 ± 0.071 | -1.026 ± 0.108 | 12.17 | -4.693 |

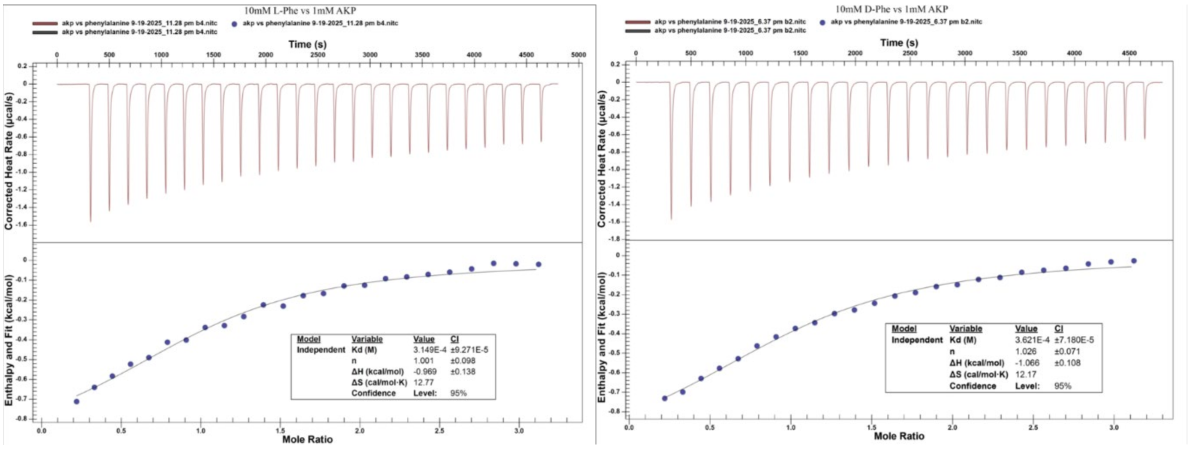


**Figure S2.** Isothermal calorimetry plots for 1 mM ALP with (a) L-phenylalanine and (b) D-phenylalanine

#### D. Kinetics Study of ALP with phosphodiesters as the substrates

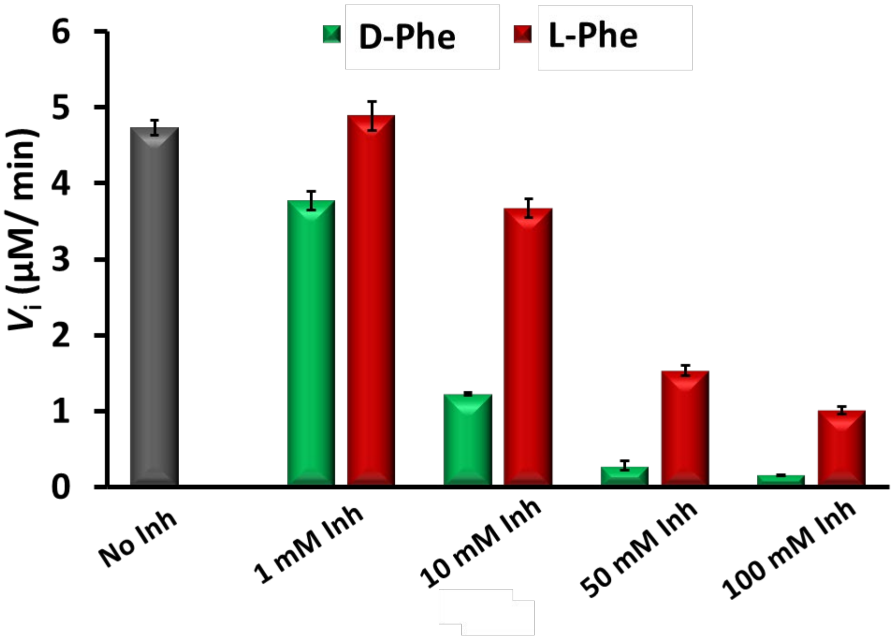


**Figure S3.** Plot represents the rate of PNP formation with increasing the inhibitor concentration. Experimental conditions: [ALP] = 100 nM, [BPNPP] = 250 μM, [D-Phe] = 0, 1, 10, 50, 100 mM, [L-Phe] = 0, 1, 10, 50, 100 mM in 100 mM HEPES Buffer, pH = 8 at 25 ℃. The error bars are derived from 3 separate individual trials.

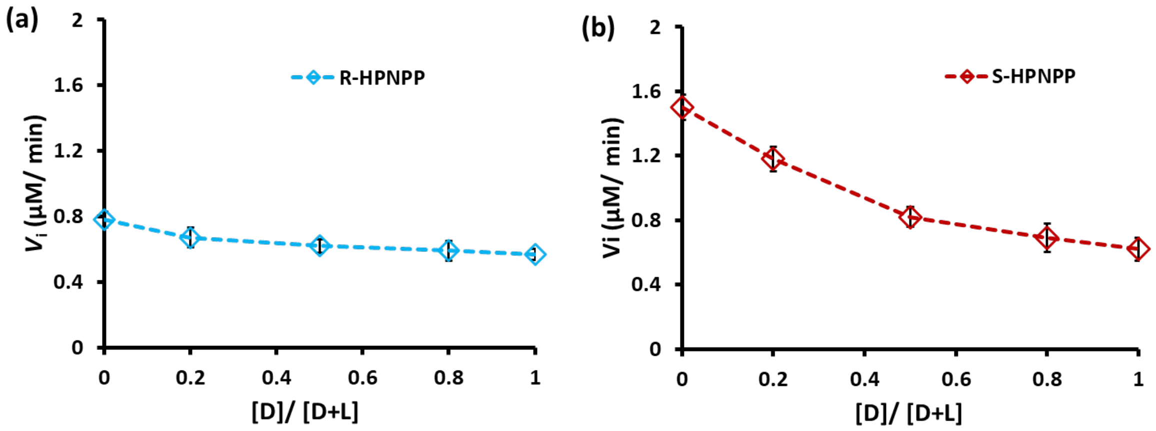


**Figure S4.** Plots represent the rate of PNP formation upon hydrolysis of HPNPP with increasing the D-Phe concentration with respect to the total inhibitor (-Phe) concentration in the reaction mixture. (a) R-HPNPP (b) S-HPNPP. Experimental conditions: [ALP] = 100 nM, [R-HPNPP] = 250 µM, [S-HPNPP] = 250 µM, [D-Phe] = 0, 20, 50, 80, 100 mM, [L-Phe] = 100, 80, 50, 20, 0 mM in 100 mM HEPES Buffer, pH = 8 at 25 °C. The error bars are derived from 3 separate individual trials.

### E. Molecular Modelling and Simulation

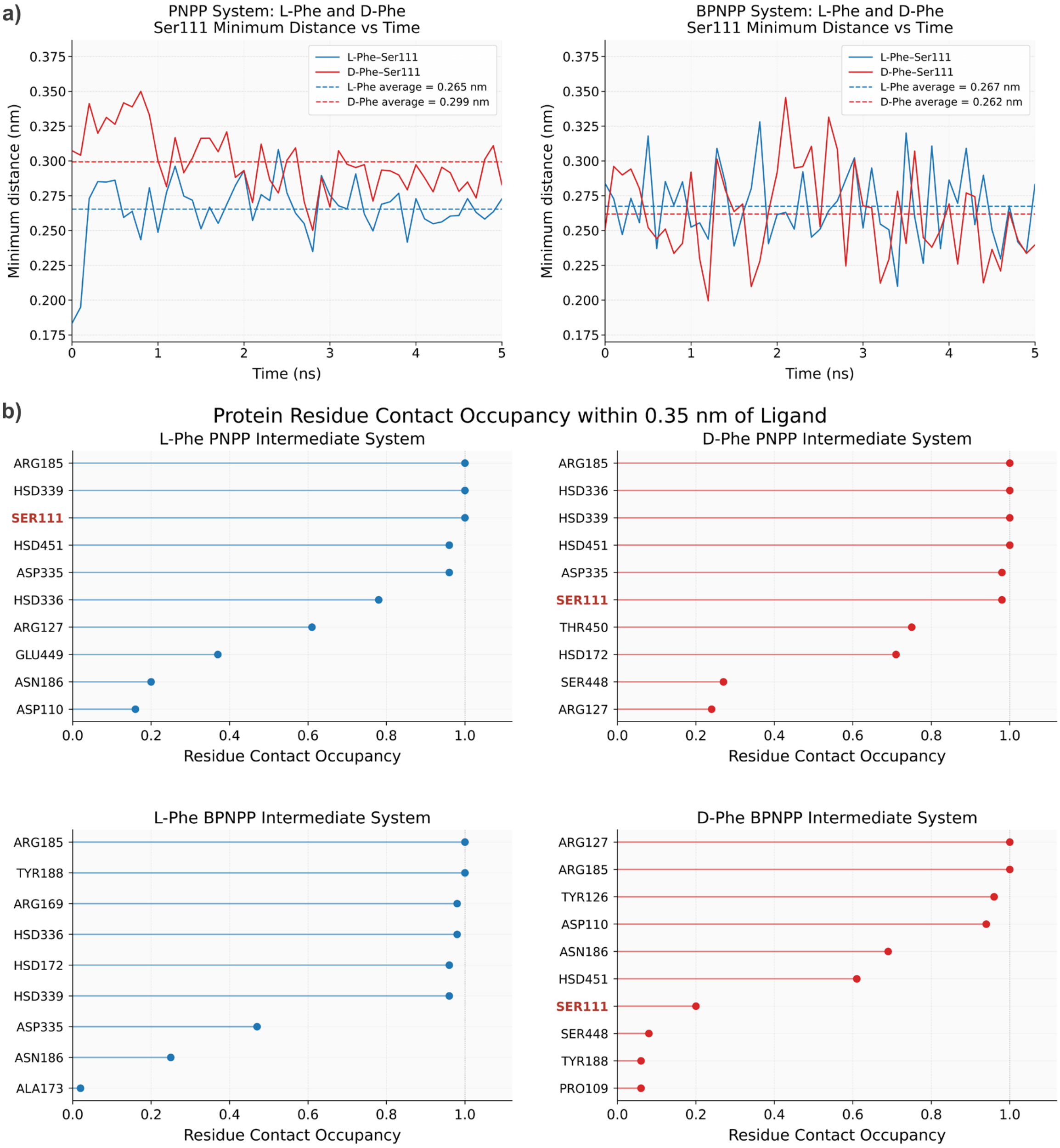



**Figure S5.** (a) The minimum distance was calculated between L-Phe or D-Phe and the complete covalent intermediate, consisting of the Ser111-phosphate (phosphoserine) intermediate for the PNPP system or the Ser111–p-nitrophenyl phosphate intermediate for the BPNPP system. The reported minimum distance represents the closest contact with any atom of the combined intermediate. (b) The protein residue contact occupancy plot evaluates each protein residue separately (the attached intermediate groups were not considered for the PNPP and BPNPP model systems). Occupancy is the fraction of simulation frames in which at least one atom of a particular protein residue was found within 0.35 nm of the ligand.

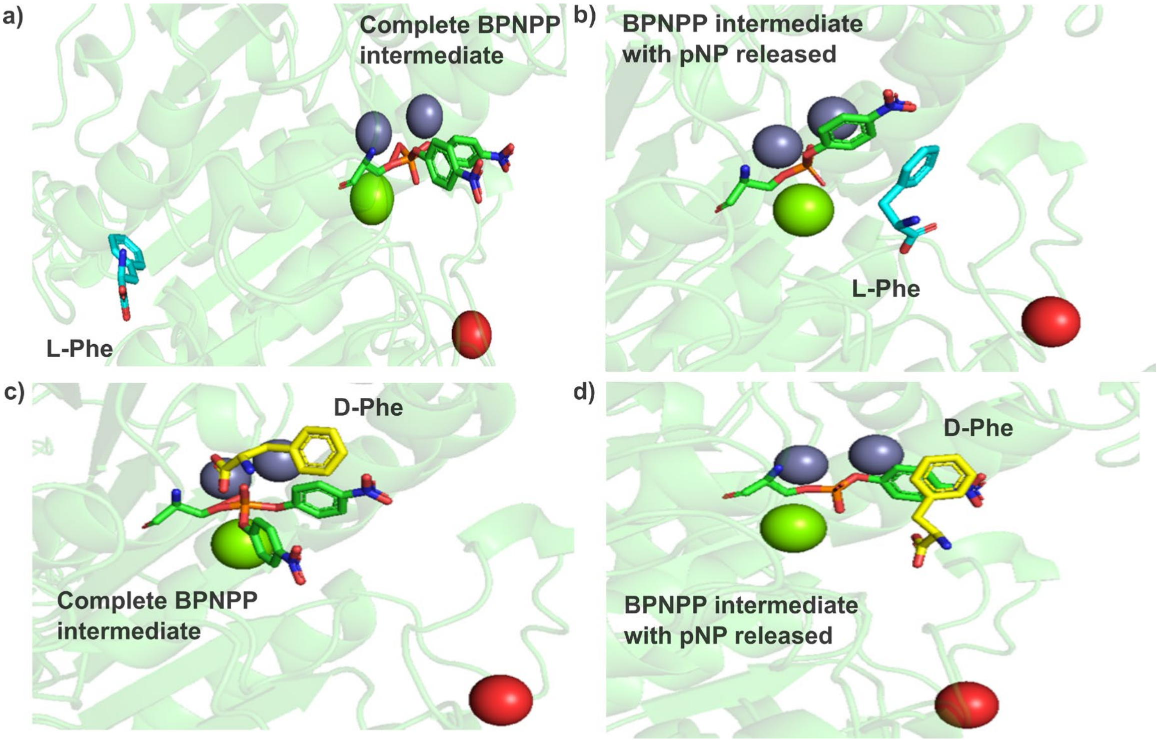


**Figure S6.** BPNPP docking model comparison. In one bovine intestinal alkaline phosphatase monomer, four metal ions are present: two zinc ions ($Zn^{2+}$), one magnesium ion ($Mg^{2+}$), and one calcium ion ($Ca^{2+}$). Zinc and magnesium ions are present in the active site. The ions are represented in the figure as coloured spheres, where green represents $Mg^{2+}$, bluish-grey represents $Zn^{2+}$, and red represents $Ca^{2+}$. (a) In the Ser111–BPNPP intermediate before leaving group departure (i.e., when both p-nitrophenyl groups are retained), L-Phe was found to dock away from the active site. (b) When the BPNPP intermediate with pNP released was modelled, L-Phe was found to dock near the active site. (c, d) In the case of D-Phe, the ligand was found to dock into the active site irrespective of the presence of the p-nitrophenol (pNP) group.

### F. HPLC Analysis

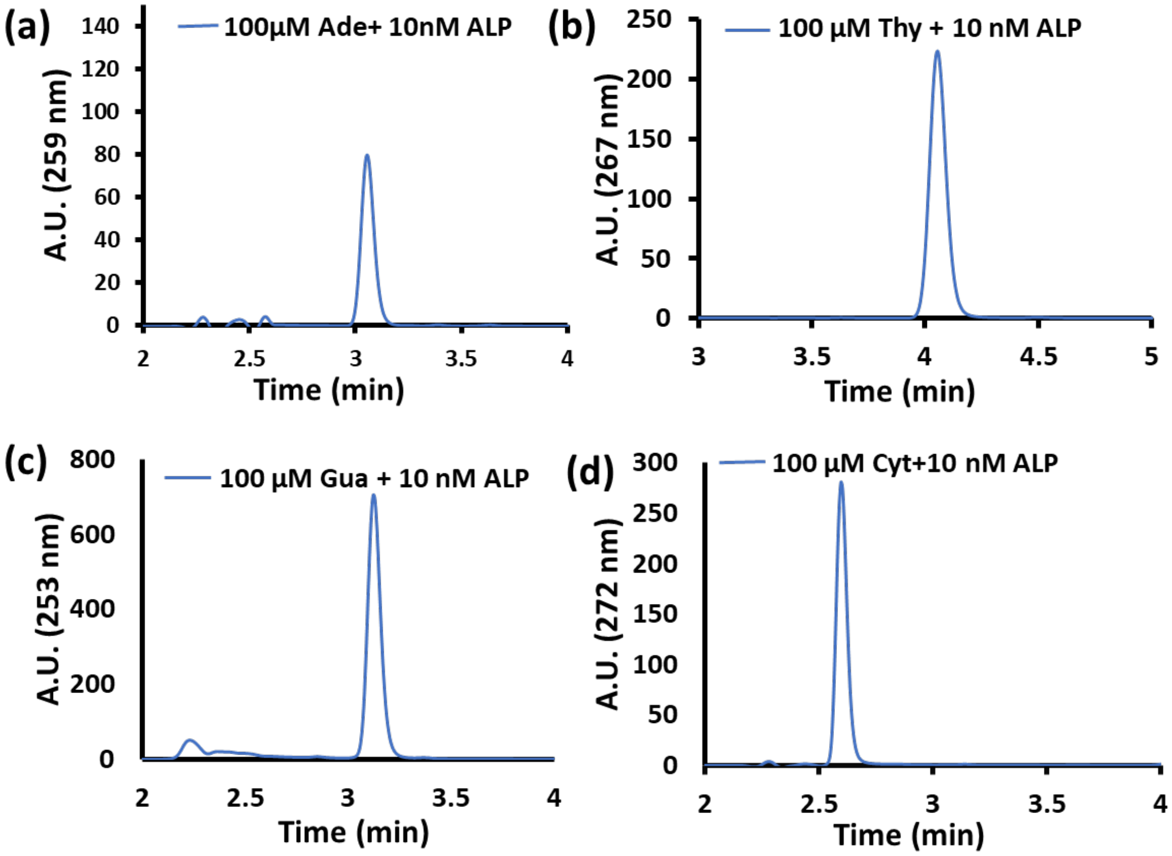


**Figure S7.** HPLC retention times of nucleosides in the presence of ALP. (a) Adenosine (b) Thymidine (c) Guanosine (d) Cytidine. The nucleosides were separated by C18 column using phosphate buffer/MeOH (80:20; v/v). Experimental condition: [ALP] = 10 nM, [Nucleoside] = 100 µM in 100 mM HEPES Buffer, pH = 8 at 25 °C.

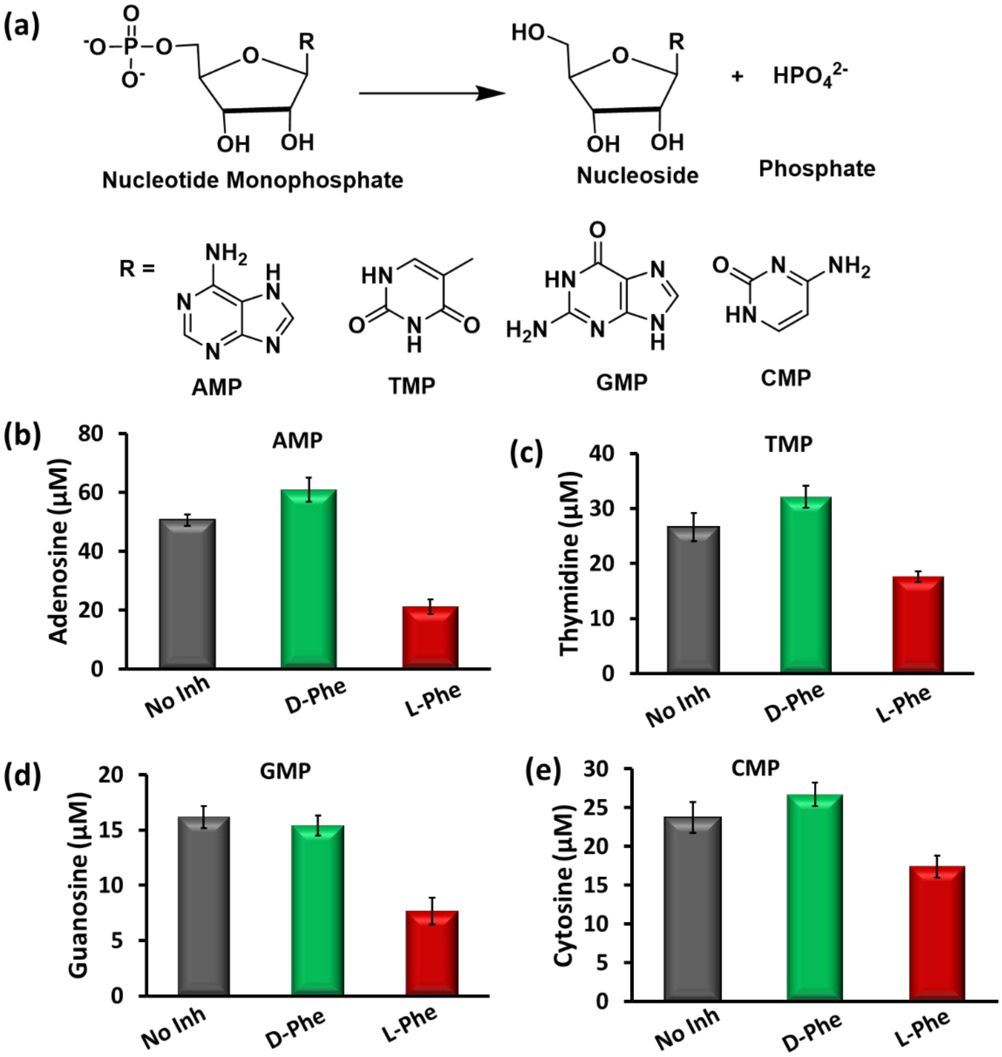


**Figure S8.** Plots represent the concentration of mononucleoside formation on hydrolysis of nucleotide monophosphate in the presence of inhibitors. (a) AMP (b) TMP (c) GMP (d) CMP. Experimental conditions: [ALP] = 10 nM, [Nucleotide monophosphate] = 90 µM, [D-Phe] = 25 mM, [L-Phe] = 25 mM in 100 mM HEPES Buffer, pH = 8 at 25 °C. The error bars are derived from 3 separate individual trials.

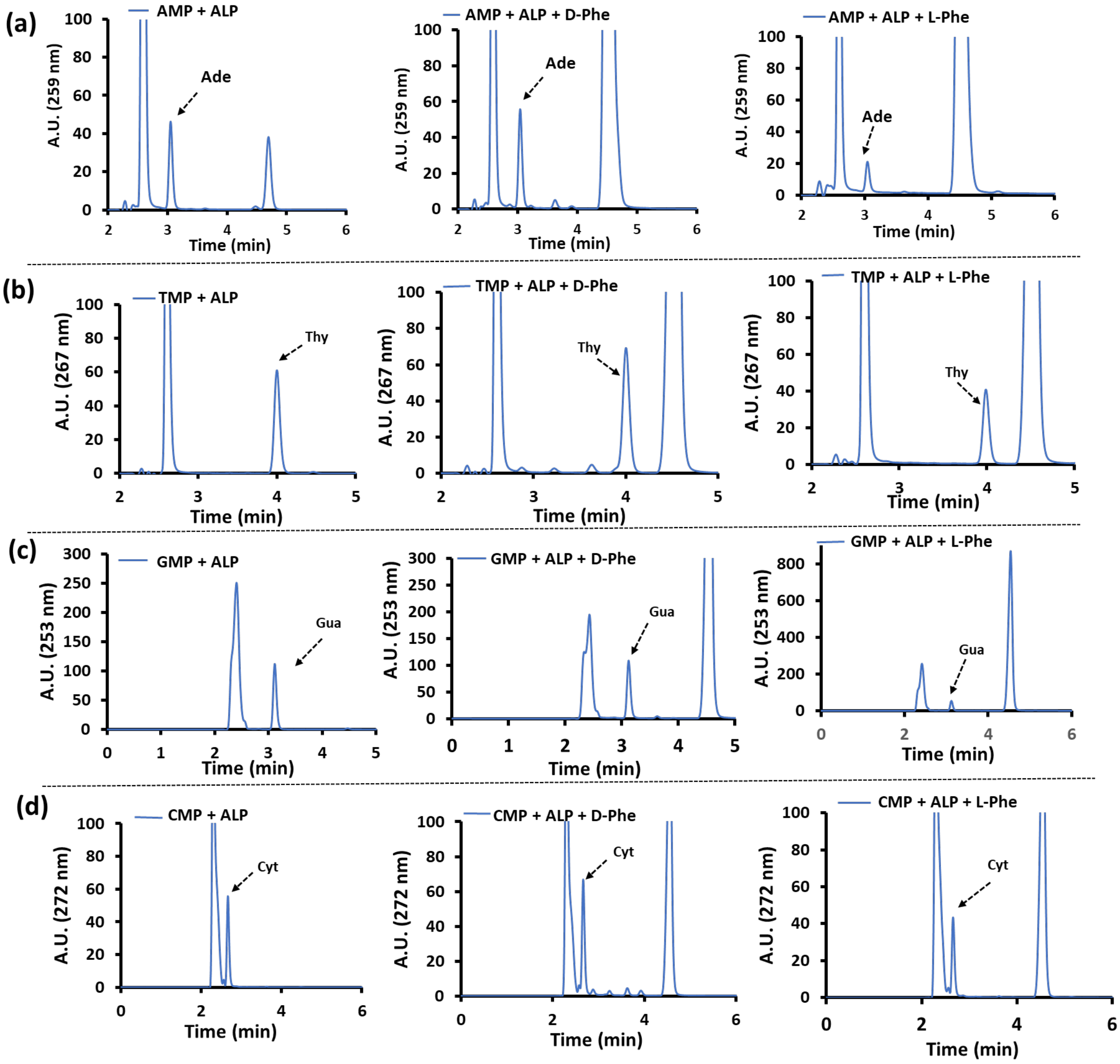


**Figure S9.** HPLC retention times for mononucleoside formation on hydrolysis of nucleotides monophosphate in the absence and presence of inhibitors. The nucleosides were separated by C18 column using phosphate buffer/MeOH (80:20; v/v). (a) AMP (b) TMP (c) GMP (d) CMP. Experimental conditions: [ALP] = 10 nM, [Nucleotide monophosphate] = 90 µM, [D-Phe] = 25 mM, [L-Phe] = 25 mM in 100 mM HEPES Buffer, pH = 8 at 25 °C.

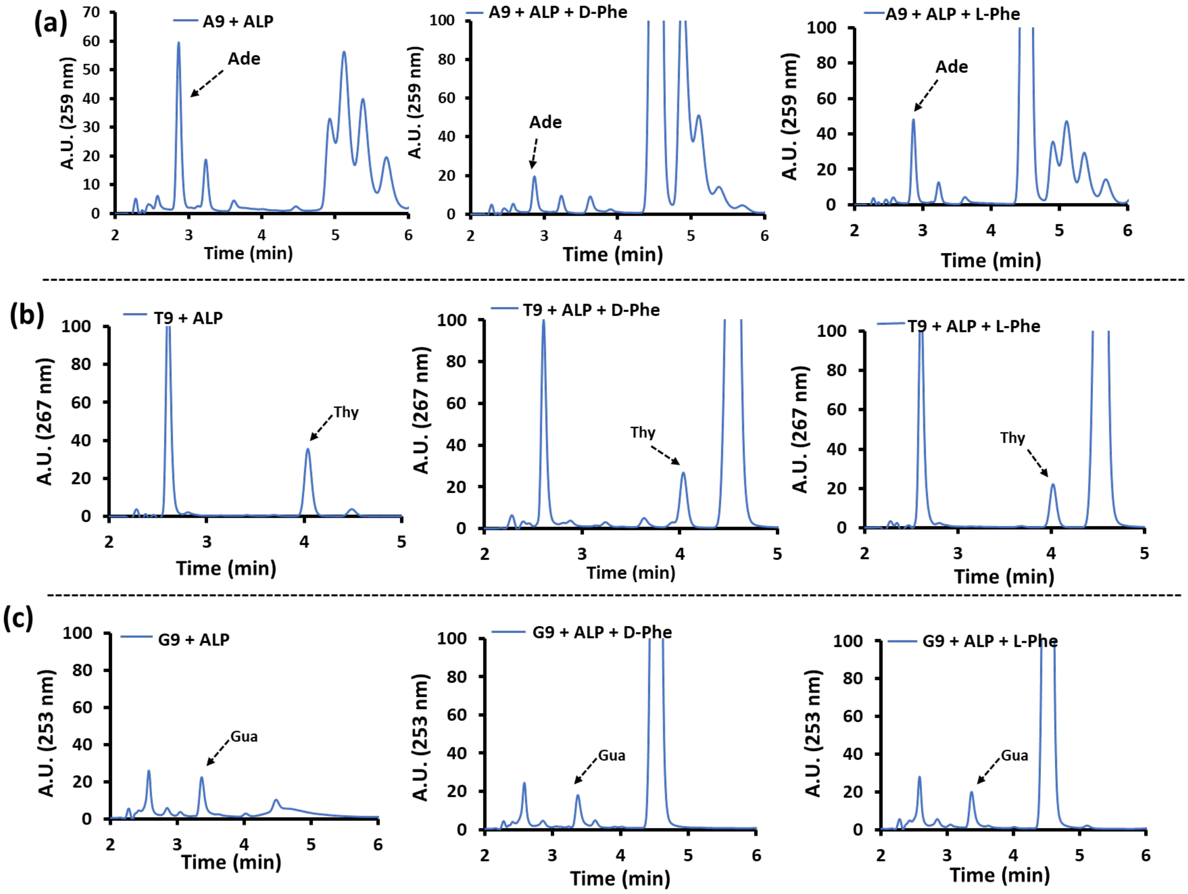


**Figure S10.** Plots represent the mononucleoside formation on hydrolysis of 9-mer oligonucleotides in the absence and presence of inhibitors. The nucleosides were separated by C18 column using phosphate buffer/MeOH (80:20; v/v). (a) $A_9$ (b) $T_9$ (c) $G_9$ Experimental conditions: [ALP] = 10 nM, [9-mer oligonucleotides] = 10 μM, [D-Phe] = 25 mM, [L-Phe] = 25 mM in 100 mM HEPES Buffer, pH = 8 at 25 °C.
